# How Do Language Models Generalize from Raw DNA?

**DOI:** 10.64898/2026.12.28.777121

**Authors:** Jinkuan Zhang, Yifan Jin

## Abstract

General-purpose language models are beginning to exhibit the ability to interpret biological information directly from raw DNA. How far does this ability generalize across genes and evolutionary lineages? Evolution leaves characteristic patterns and information in DNA sequences. We introduce **DNA-1000**, a benchmark designed to investigate whether language models can extract evolutionary information from raw DNA. DNA-1000 comprises 1,000 complete coding sequences from 20 housekeeping gene families shared by 50 species spanning all three domains of life. Given a single DNA sequence and a list of candidate species, Astra 6.3 and Opus 5.6 achieve species identification accuracies of 46.7% and 84.1%, respectively. Both models consistently recognize broad evolutionary lineages across genes and preferentially select close relatives when they misidentify a species. Codon usage bias alone cannot fully explain this ability. Our findings suggest that general-purpose language models can extract evolutionary information directly from raw DNA, revealing an emerging capacity to understand DNA.

## 1. Introduction

Recent advances in general-purpose language models have extended their capabilities beyond natural language to the interpretation of biological sequences. In Claude Conjectures, language models examined genomic sequences to identify previously uncharacterized biological phenomena. In an accompanying evaluation, two models recovered nearly all observed exon junctions in genomic regions sampled from 35 recently released eukaryotic genomes (Yoon et al., 2026). These developments suggest that language models can acquire biological regularities that allow them to make predictions directly from nucleotide sequences. However, the extent to which these capabilities generalize across the diversity of biological sequences remains poorly understood.

Biological origin provides a natural setting for investigating this question. Throughout evolution, organisms retain genes responsible for essential cellular functions while accumulating sequence differences that reflect their evolutionary histories. Consequently, genes encoding different proteins within the same organism can share characteristic sequence patterns, while corresponding genes in closely related organisms can exhibit subtle but informative differences. This combination of conservation and divergence allows us to investigate whether language models recognize biological patterns that recur across genes and how finely they distinguish evolutionary lineages.

Existing benchmarks have evaluated the ability of language models to identify the source species of genomic fragments (Shang et al., 2025) and distinguish broad taxonomic groups (Long et al., 2026). However, evaluating independently sampled genomic fragments leaves two important aspects of generalization unresolved. First, successful recognition may be concentrated in particular genes, making it difficult to establish whether the same capability extends across genes with different biological functions. Second, conventional species-level accuracy treats all incorrect predictions equally, obscuring potentially informative distinctions between closely related and evolutionarily distant organisms.

To address these limitations, we introduce **DNA-1000**, a benchmark designed to investigate how language models generalize from raw DNA across genes and evolutionary scales. DNA-1000 comprises 1,000 naturally occurring coding sequences from 20 housekeeping gene families shared by 50 species spanning all three domains of life. By systematically varying the gene family and the source organism, our design enables controlled comparisons of biological recognition across genes, species and evolutionary lineages. We further investigate the sequence properties underlying recognition through controlled perturbations of nucleotide and codon order, complemented by an analysis of the predictive information that codon usage carries across gene families.

Our main contributions are threefold.

- We introduce **DNA-1000**, a biologically motivated benchmark for evaluating general-purpose language models directly on raw coding sequences.
- We establish an evaluation framework grounded in evolutionary conservation and divergence that characterizes generalization across genes and the evolutionary resolution of model predictions.
- We demonstrate that language models recover broad evolutionary origin more consistently than exact species identity across genes, and that native sequence order contributes to recognition even when codon frequencies are preserved.

## 2. Related Work

### General-purpose language models on raw DNA

GeneTuring asks models to identify the source organism of short DNA fragments sampled from seven genomes and awards partial credit for a correct but less specific answer (Shang et al., 2025). GenomeQA asks models to classify genomic fragments as eukaryotic, prokaryotic, or viral (Long et al., 2026). In a test of generalization to newly released genomes, Yoon et al. (2026) evaluated exon prediction on sequences published after the models’ training cutoffs. How general-purpose language models generalize beyond natural language to biological sequences remains an open question. We investigate this form of generalization by examining whether models can distinguish organisms at different evolutionary scales and whether this ability extends across genes with different biological functions.

### Learning to identify species from DNA

DNA barcoding uses a standard genetic marker to link a specimen to a species in a reference collection (Hebert et al., 2003). BarcodeBERT learns representations of these marker sequences for taxonomic classification (Millan Arias et al., 2026). DNABERT-S learns to distinguish species using pairs of fragments from the same genome. A classifier trained on a few labeled examples can then identify species absent from the initial contrastive training (Zhou et al., 2025). We ask whether general-purpose language models can already associate DNA with species names without task-specific training or labeled sequence examples in the prompt.

### Evolutionary information in coding sequences

A coding sequence can reveal its origin through both the protein it encodes and the choice of codons. Embeddings from protein language models can help predict whether two proteins come from the same species (Hallee et al., 2026). Even when two organisms produce identical proteins, their coding sequences can differ because the organisms favor different synonymous codons (Plotkin & Kudla, 2011; LaBella et al., 2019). Novoa et al. (2019) used these preferences to predict the domain of origin of individual genes. We test how well codon preferences distinguish species on held-out gene families and whether language models remain sensitive to codon order when codon frequencies are fixed.

## 3. The DNA-1000 Benchmark

### Overall design

*How do language models generalize from raw DNA?* We ask whether general-purpose language models can apply what they learned during pretraining to recognize biological patterns directly in nucleotide sequences. We chose biological origin as a test because DNA retains information about an organism’s evolutionary history. Given an anonymous coding sequence (CDS) and a list of candidate species, the model selects the most likely source. We provide no gene names, annotations, or labeled examples.

We selected 20 housekeeping gene families in 50 species and retained one complete CDS for each species and family, yielding 1,000 questions.

### 3.1. Biological Motivation

#### Why housekeeping genes?

A model might identify the source of a gene simply by recognizing a function unique to one lineage. Choosing families shared by every organism removes this shortcut. Housekeeping genes support basic cellular processes essential for survival, such as protein synthesis (Ban et al., 2014; Melnikov et al., 2018). We use *housekeeping* to describe this conserved role. Whether loss of a particular gene is lethal can vary across species.

We chose housekeeping genes because their essential cellular functions impose evolutionary constraints on their encoded protein sequences. The resulting conservation makes it more difficult to infer the species of origin from the amino acid sequence alone. Even when the amino acid sequence is identical, the underlying DNA can retain species-specific information through synonymous codon usage (Plotkin & Kudla, 2011).

Of the 20 genes, 12 encode ribosomal proteins, three encode enzymes that charge tRNAs, and two encode translation elongation factors. The remaining three participate in protein translocation, glycolysis, and nucleotide synthesis, respectively (Table A2).

### 3.2. Evaluation Framework

Conservation lets us compare the same gene families across species. Divergence leaves clues to each gene’s origin in its sequence. We evaluate generalization along two dimensions.

#### Evolutionary resolution

Recognizing the gene family alone leaves all 50 species equally likely. A model may recognize a lineage yet struggle to distinguish its members. We score the same prediction at several taxonomic resolutions and examine whether errors concentrate among close relatives of the source.

#### Generalization across genes

For each species, we compare the model’s predictions across 20 genes. This distinguishes recognition confined to a few distinctive genes from recognition that persists across genes with different cellular functions.

Genes encoding different proteins can share a preference for the same synonymous codons. To investigate which sequence properties support recognition, we test how well these preferences predict origin across genes and how much recognition at each resolution depends on native codon order.

### 3.3. Benchmark Construction

To study how language models generalize across genes and evolutionary lineages, we sought to compare coding sequences with conserved biological functions across all 50 species. We retrieved coding sequences from KEGG GENES and used KEGG Orthology annotations to identify corresponding functional families across organisms (Kanehisa et al., 2023). For ribosomal proteins, we followed the unified nomenclature of Ban et al. (2014) to establish correspondences across the three domains of life.

We screened candidate sequences for coding completeness and consistency with their annotated protein sequences. We also screened for fragments, pseudogenes, and genes annotated as encoding mitochondrial or plastid proteins to reduce variation arising from incomplete annotations or differences in cellular localization. When multiple candidates satisfied these criteria, we selected one representative per species and gene family (Appendix A). The resulting panel contains 1,000 distinct, complete coding sequences from 20 gene families shared across 50 species.

#### Sampling across evolutionary scales

The panel includes eight bacteria from seven phyla, six archaea including an Asgard archaeon, and 36 eukaryotes spanning animals, fungi, plants, and several unicellular lineages (Figure 10). We included human and chimpanzee, mouse and rat, and rice and sorghum to compare closely related species within primates, rodents, and grasses.

### 3.4. Evaluation Protocol

#### Model inputs

We randomized the order of the questions and assigned anonymous IDs. Each question contains only the ID and the complete 5^*′*^ to 3^*′*^ CDS, without introns, untranslated regions, or flanking DNA. Models receive a list of 50 scientific names and their codes and return one code per question. All 1,000 questions are evaluation items.

#### Question presentation

We present either one query per session or 100 queries per batch. In the single-sequence and matched shuffle evaluations, the prompt allows repeated choices and prohibits external lookups, alignments, scripted feature extraction, and inference from class quotas.

#### Scoring at three resolutions

We score each answer by cellular organization (eukaryotes versus bacteria and archaea combined), domain (Bacteria, Archaea, or Eukarya), and species. Exact species accuracy is the primary metric, with 2% expected under uniform guessing. Because 72% of the sequences are eukaryotic, we also report balanced binary accuracy, the mean of the two class recalls.

Table G1 shows how we use the same predictions to compare genes and organisms.

#### Sequence perturbations

A model relying only on codon frequencies should be insensitive to codon order. We test this prediction by shuffling whole codons within each CDS, which preserves their counts. We also shuffle individual bases to preserve nucleotide counts while disrupting codon frequencies. We compare both versions with intact DNA in matched batches (Table G2).

#### Prediction across gene families

To measure how much information codon usage carries across genes, we hold out each family in turn. A separate classifier estimates a codon frequency profile for each organism from the other 19 families and assigns each held-out sequence to the closest profile. Only this classifier receives labeled sequences.

These tests measure how consistently models recognize biological origin across genes and how that ability depends on sequence order. Because the records are public, we cannot rule out recall of sequences encountered during pretraining.

## 4. Experiments

### 4.1. Experimental Setup

#### Single-sequence evaluation

We evaluated Astra 6.3 and Opus 5.6 on all 1,000 natural sequences, starting a fresh session for each question. Both models received the same Chinese prompt and 50 candidates at the xhigh reasoning setting. System instructions differed. A fresh session prevents comparison with other sequences or earlier answers. We use these runs to evaluate recognition across genes and evolutionary resolution.

#### Batched evaluations

Five models answered the same questions in ten batches of 100 in an earlier study. We report these runs separately because prompts, interfaces and output budgets varied. For the perturbation experiments, we matched the instructions, candidate list, batch membership and question order across natural and shuffled inputs within each model. We estimate the effect of shuffling relative to these matched natural sequences.

### 4.2. Species Recognition from Raw DNA

Given one anonymous coding sequence at a time, Astra identifies the source species in 46.7% of cases and Opus in 84.1% (Table 1). Uniform guessing within the correct domain would yield 6%. Both models therefore recover information that distinguishes organisms within the same domain.

**Table 1.**
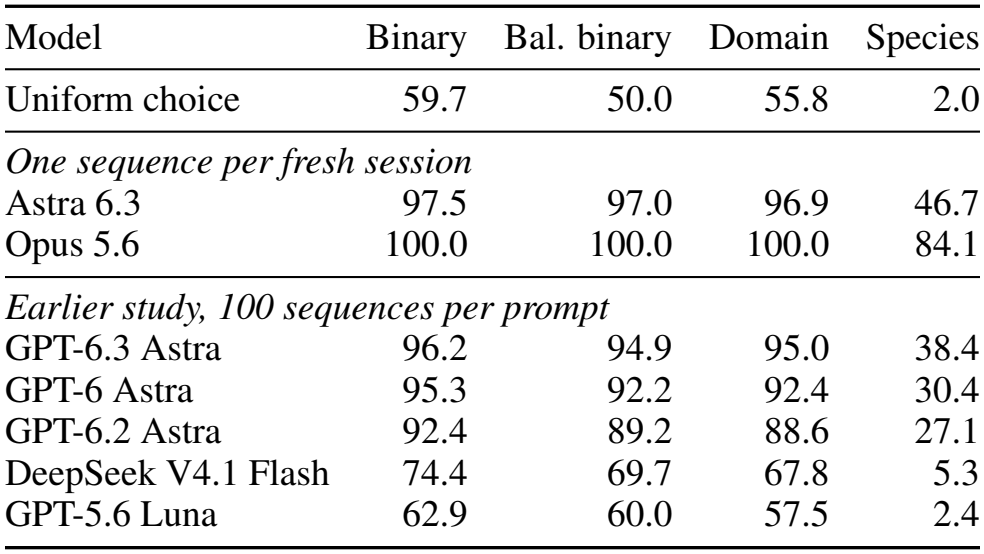
Accuracy at three resolutions (%). Binary scores distinguish eukaryotes from prokaryotes. Bal. binary averages the two recalls. The uniform baseline assigns equal probability to each species. The DeepSeek version is V4.1 Flash 1214.

#### Recognition at different resolutions

Domain accuracy reaches 96.9% for Astra and 100% for Opus. Of Astra’s 533 incorrect species predictions, 502 still identify the correct domain, as do all 159 of Opus’s errors. The largest loss of accuracy occurs when we require the exact species.

The earlier five-model evaluation illustrates how much a coarse score can conceal. GPT-6.3 Astra exceeds GPT-6 Astra by 0.9 percentage points on the eukaryote–prokaryote distinction, 2.6 points on domain and 8.0 points on species. Of the net gain of 80 correct species predictions, 26 reflect fewer errors across domains and 54 reflect fewer errors within domains. Domain accuracy alone misses two thirds of the difference.

### 4.3. Generalization across Genes and Functions

On the same 50 species, accuracy ranges from 36% to 58% across gene families for Astra and from 70% to 96% for Opus. Both exceed the 2% chance level in every family. These averages leave open whether the models recognize the same organisms each time.

#### Recognition of the same organism across genes

For each species, we count how many of its 20 genes yield the correct domain and how many yield the exact species. Figure 1 varies the number of correct predictions required.

**Figure 1.**
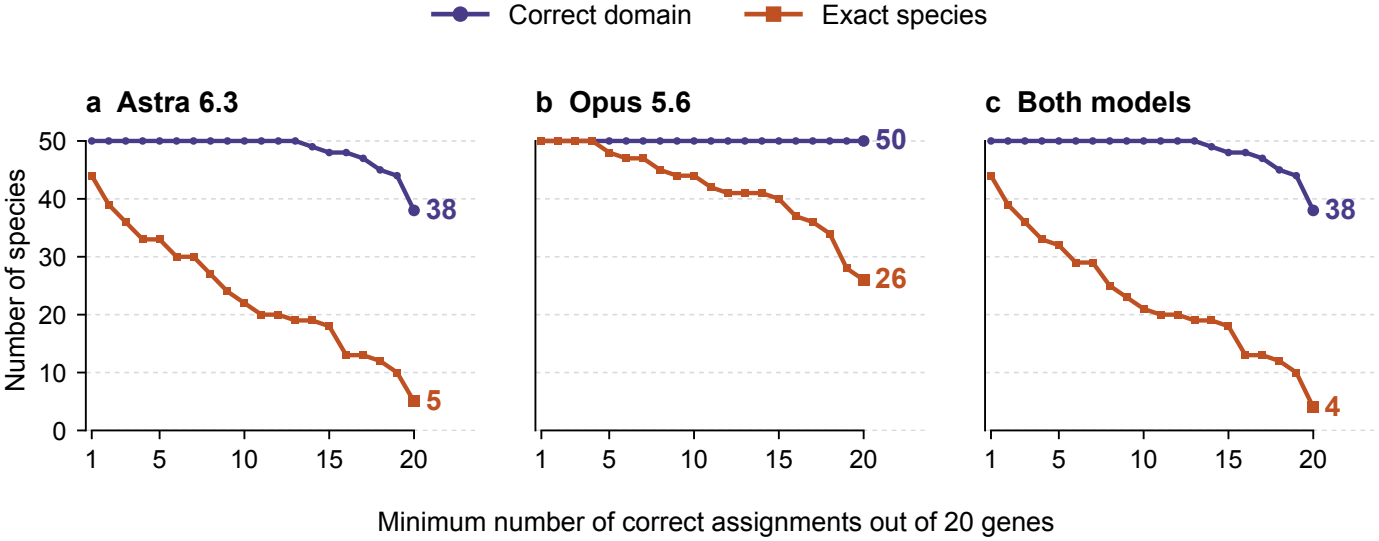
Recognition across genes at two evolutionary scales. Each curve counts species with at least *k* correct calls out of 20. In (c), both models must meet the threshold for the same species.

For 38 of the 50 organisms, both models identify the correct domain from every gene. Only four organisms meet this criterion for exact species recognition. Requiring 15 correct predictions instead of 20 gives 48 and 18 organisms, respectively. For four species, Astra identifies the domain on every gene and the species on none.

A preference for a name can inflate recall. Astra identifies five species on all 20 genes but uses each name for other organisms as well. Of the 26 species Opus always identifies, 20 receive no false positives (Appendix B).

#### Recognition across cellular functions

Within each species we pair each of the 17 translation genes with each of the three genes outside translation. We group these pairs by whether the model identifies the species from the translation gene, then score its prediction on the other gene (Table 2).

**Table 2.** Species accuracy on genes outside translation. Each column scores the non-translation gene in a pair. The 2,550 pairs per model reuse the same 1,000 predictions and are statistically dependent.

|  | Translation gene |  |  |
| Model | Correct | Incorrect | Overall |
|---|---|---|---|
| Astra 6.3 | 74.8% (889/1,188) | 23.3% (318/1,362) | 47.3% |
| Opus 5.6 | 92.7% (1,977/2,133) | 55.9% (233/417) | 86.7% |

When the model identifies the species from the translation gene, accuracy on the paired gene is higher for both Astra (74.8% versus 23.3%) and Opus (92.7% versus 55.9%). The association persists within Eukarya (66.4% versus 21.3% and 89.0% versus 55.6%, respectively). The genes appear in separate sessions. The association can reflect how readily each species is recognized across functions.

### 4.4. Evolutionary Resolution of Species Recognition

A prediction can fall within the correct domain by chance, especially for the 36 eukaryotes that account for most of the panel. A more informative test is whether a model favors the source’s close relatives among the many species in that domain. We examine three pairs of relatives and then extend the analysis to all 36 eukaryotes.

#### Recognition within lineages

For each pair, we compare how often the model selects either name on the pair’s 40 sequences and on the other 960. We also count families in which it assigns *both* sequences correctly. Consistently choosing one member can yield a high rate of lineage recognition while failing this second test. All questions retain the original 50 choices.

Opus selects rice or sorghum for 37 of the 40 grass sequences and never selects either for the other 960. Yet it assigns both grasses correctly in just six of 20 families, compared with eight for mouse and rat and 18 for human and chimpanzee (Table C1). Astra calls 23 grass sequences rice and none sorghum.

The earlier GPT-6.2 Astra run illustrates the distinction particularly clearly. The model selects rice or sorghum for 55.0% of their sequences and 3.6% of all others, yet the two grasses have identical distributions of predicted labels when we group responses into rice, sorghum and other species (Appendix C).

#### Relatedness across the eukaryotic panel

Eukaryotic queries account for 466 of Astra’s 533 errors and 158 of Opus’s 159. We analyze the 453 and 158 errors, respectively, for which the predicted species is also a eukaryote. For each source we rank the 35 alternatives by median protein sequence identity across the *other* 19 families. This gives a measure of relatedness within the panel that excludes the gene being classified (Appendix D).

Some species attract many more predictions than others. To measure how much this preference alone could explain, we randomly reassign the incorrect labels within each gene family, rejecting assignments that produce a correct answer. Each reassignment preserves which queries the model missed and how often it chose each wrong name.

In fresh sessions, Astra assigns 31.2% of its errors within Eukarya to one of the five closest relatives, compared with 18.4% under reassignment. For Opus the corresponding rates are 46.8% and 20.1% (Figure 2). Even after excluding queries from the six species in Table C1, the excess is 6.6 percentage points for Astra and 12.9 for Opus. The tendency to choose a relative thus extends beyond the three selected pairs.

**Figure 2.**
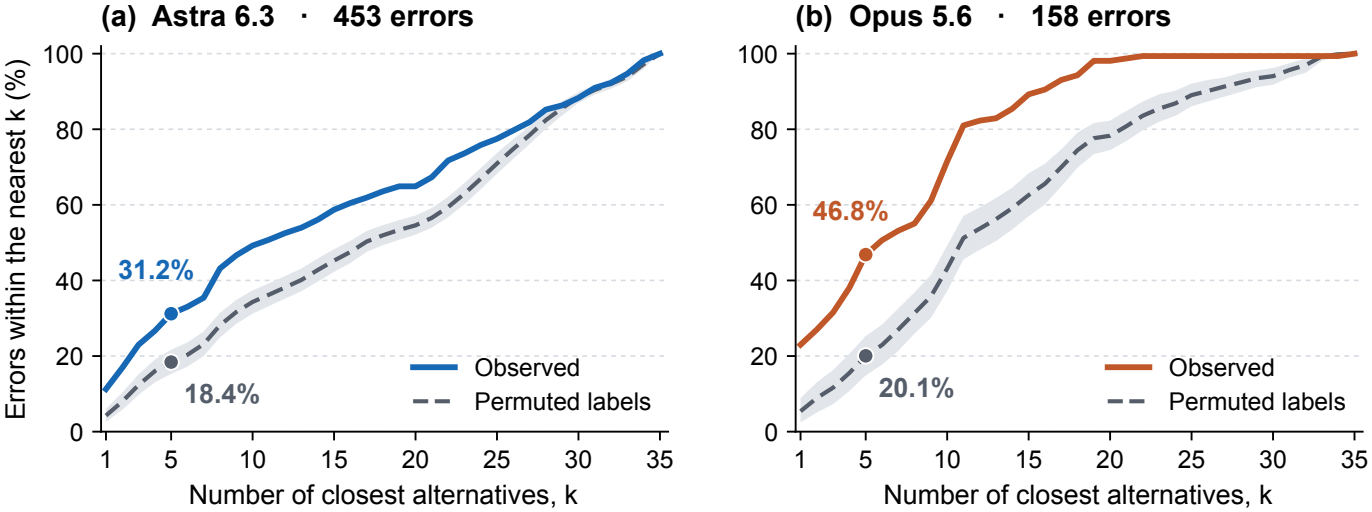
Errors within Eukarya concentrate among close relatives. Solid curves show the fraction of errors assigned to one of the *k* closest alternatives. Dashed curves and shaded bands show the mean and pointwise central 95% range over 9,999 permutations of the incorrect labels.

#### Sensitivity to the sampled organisms

To include all 35 alternatives, we score proximity on a linear scale from 100 for the closest to zero for the most distant. Mean proximity exceeds the reassignment baseline by 9.1 points for Astra and 17.5 for Opus. Resampling species and families gives 95% intervals of [*−*0.2, 17.6] and [10.3, 24.4], respectively. The size of the effect for Astra is sensitive to which organisms and genes we sample.

In the earlier evaluation, the three Astra runs exceed the baseline by 7.5 to 9.0 points. Estimates for DeepSeek and Luna are 1.6 and 2.3 points, with both intervals spanning zero (Appendix D). The amount of information about ancestry in a wrong answer varies across runs.

#### Relatedness and task difficulty

Accuracy declines as the closest alternative becomes more similar in nucleotide sequence. This association largely disappears after adjustment for species and family (Appendix D). Relatedness more clearly predicts *which* species the model chooses when it errs.

### 4.5. Contributions of Codon Usage and Sequence Order

We compare natural DNA with both shuffles in ten matched batches covering the same 1,000 questions (Figure 3).

**Figure 3.**
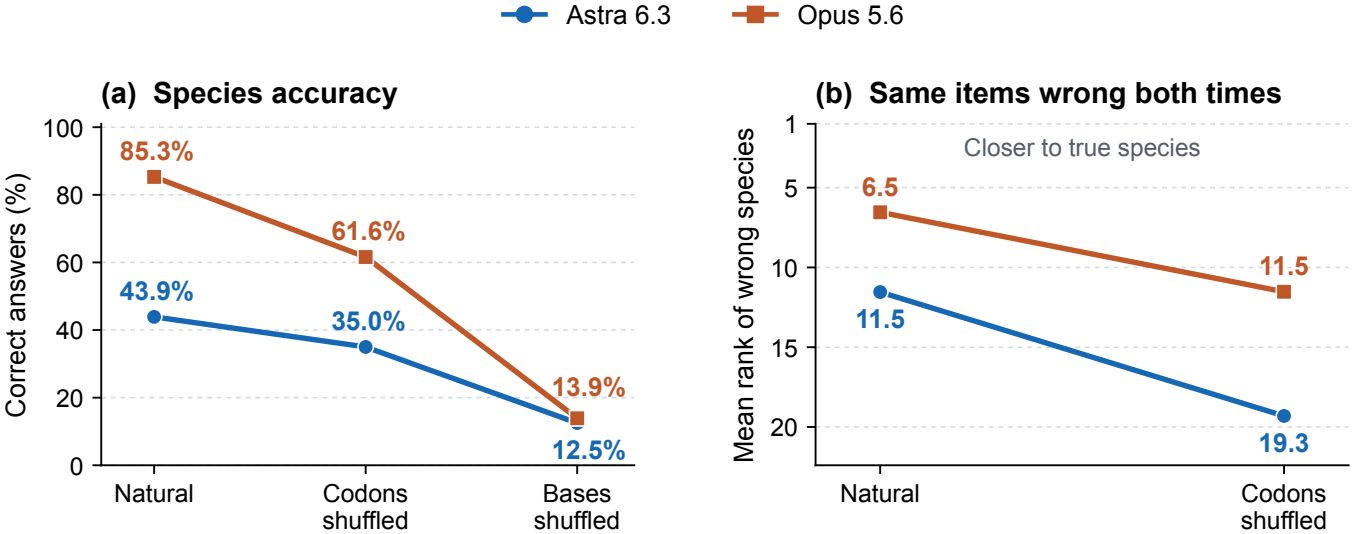
Sequence order affects species accuracy and the relatedness of errors. (a) Accuracy across 1,000 matched queries per condition. (b) Mean rank of the predicted species on queries misclassified within Eukarya in both the natural and codon-shuffled conditions (385 for Astra and 116 for Opus). Rank 1 denotes the closest alternative.

#### Native sequence order

Shuffling whole codons preserves their frequencies but reduces species accuracy from 43.9% to 35.0% for Astra and from 85.3% to 61.6% for Opus. The number of species identified from all 20 genes falls from 3 to 1 for Astra and from 25 to 10 for Opus.

#### Codon usage

Shuffling individual bases reduces accuracy further to 12.5% and 13.9%. At fixed base counts, keeping triplets intact raises accuracy by 22.5 percentage points for Astra and 47.7 for Opus. Intact triplets preserve both codon usage and amino acid composition. Neither model identifies any species on all 20 base-shuffled inputs.

#### Evolutionary resolution

After codon shuffling, errors across domains increase by 79 for Astra and 22 for Opus. Errors within the correct domain increase by 10 and 215, respectively (Table 3). The two models thus lose accuracy at different evolutionary scales.

**Table 3.**
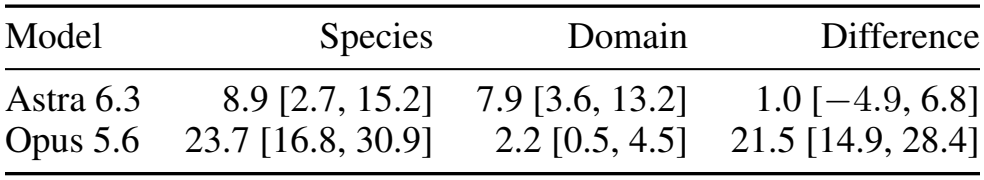
Accuracy loss after codon shuffling (percentage points). The difference is species loss minus domain loss. Brackets give paired 95% resampling intervals (Appendix E).

| Model | Species | Domain | Difference |
|---|---|---|---|
| Astra 6.3 | 8.9 [2.7, 15.2] | 7.9 [3.6, 13.2] | 1.0 [−4.9, 6.8] |
| Opus 5.6 | 23.7 [16.8, 30.9] | 2.2 [0.5, 4.5] | 21.5 [14.9, 28.4] |

Across 720 eukaryotic queries, codon shuffling reduces the share assigned to the source or one of its five closest relatives from 59.3% to 30.4% for Astra and from 90.1% to 64.5% for Opus. Even on queries missed within Eukarya in both conditions, errors move farther from the source on average (Figure 3b and Appendix E).

### 4.6. Cross-Gene Prediction from Codon Usage

Recognition persists when codons are out of order. To test whether their frequencies carry information across genes, we estimate species profiles from 19 families and predict the species of each sequence in the remaining family. We repeat this for all 20 families. Only the classifier receives the 950 labeled examples in each round.

A feature can help identify the source of a different gene when it varies more between species than within them. Among the eight bacteria, the standard deviation of mean GC content across species is 8.1 percentage points, compared with 2.3 points on average across genes within a species. Among eukaryotes these values are 5.5 and 3.6 points.

#### Position within a codon

Counting bases separately by codon position raises species accuracy from 25.9% to 36.1% (Figure 4). The third position alone yields 30.5%, compared with 14.3% for the first two together. Many synonymous codons differ at the third position (Plotkin & Kudla, 2011).

**Figure 4.**
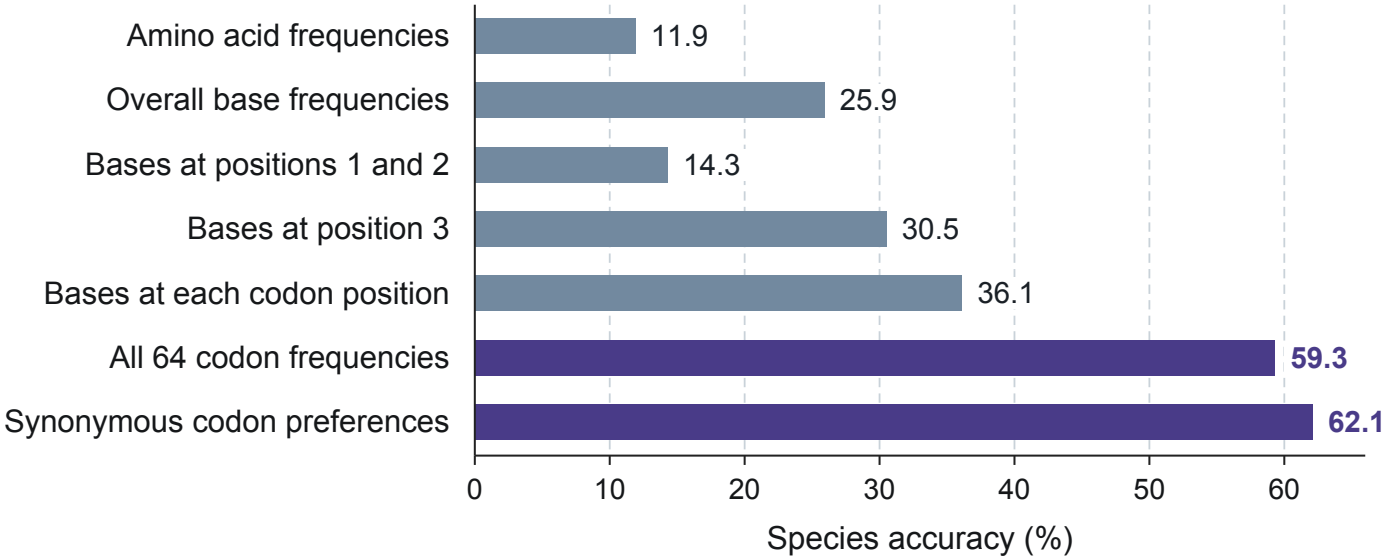
Species accuracy on held-out gene families. Each sequence contributes one prediction to each bar. Position-specific profiles count nucleotides separately at the indicated positions within a codon. The final classifier compares codon preferences within each amino acid, weighted by its frequency in the query.

#### Choice among synonymous codons

Amino acid frequencies yield 11.9% accuracy and all 64 codon frequencies yield 59.3%. We next compare relative codon frequencies separately for each amino acid, weighting each comparison by how often that amino acid occurs in the query. This rule identifies the species of 621 of 1,000 held-out genes (62.1%). Giving equal weight to each observed amino acid with multiple codons yields 56.0% (Appendix E).

#### Implications for language models

The 64-codon classifier also tends to confuse related eukaryotes (Appendix F). Codon frequencies alone can thus produce errors that track ancestry. Shuffling codons leaves every prediction of this classifier unchanged. Both language models lose accuracy, so codon counts alone cannot account for their behavior. The shuffle disrupts amino acid order, local motifs and potentially familiar stretches of DNA together.

## 5. Discussion

Our findings suggest that general-purpose language models exhibit an emerging ability to extract evolutionary information directly from raw DNA. Despite substantial differences in nucleotide sequences and biological functions across genes, the models can consistently recognize the biological origins of many sequences. By selecting gene families shared across all 50 species, DNA-1000 allows us to investigate how this ability generalizes across genes while the biological question remains unchanged. The consistency of species recognition across functionally distinct genes suggests that language models can recognize sequence characteristics that extend beyond individual genes.

Evolution provides a biological basis for this form of generalization. Genes within a genome experience common mutational processes and share aspects of their evolutionary history, allowing characteristic sequence patterns to emerge across genes with different cellular functions. Many of these patterns may also be inherited by evolutionarily related organisms. Even among incorrect predictions, both models preferentially selected close relatives of the source after accounting for their preferences for particular species names.

The relationship between sequence similarity and recognition accuracy offers further insight into the nature of this ability. Although recognition accuracy generally declined with increasing similarity to the closest alternative, this association largely disappeared after accounting for species and gene family. One possible explanation is that the ability to identify an organism depends substantially on genome-wide sequence characteristics that distinguish it from other candidate species. The evolutionary composition of the candidate set may therefore influence recognition difficulty, even when the number of candidates remains fixed. Understanding how these organism-level characteristics contribute to recognition could help explain why some species are consistently identifiable across diverse genes.

An important question is which properties of DNA support this recognition. Synonymous codon usage provides a particularly informative explanation because it can vary among species while persisting across genes encoding different proteins (Plotkin & Kudla, 2011; LaBella et al., 2019). The performance of our codon-based classifiers demonstrates how much information about biological origin can be recovered from these statistical properties alone. However, both language models exhibited substantial sensitivity to sequence order even when codon frequencies were preserved. Disrupting native codon order also shifted incorrect predictions toward more distant relatives. Together, these observations suggest that language models are sensitive to additional evolutionary information associated with the arrangement of nucleotides.

We cannot determine whether the DNA sequences in our benchmark were encountered during pretraining or to what extent memorization contributed to the observed performance. Furthermore, even homologous ribosomal proteins exhibit lineage-specific structural variations (Melnikov et al., 2018), and differences in their amino acid sequences may carry evolutionary information. Without access to the models’ intermediate reasoning, we cannot rule out the possibility that they relied on features of the encoded proteins to identify the source species.

DNA encodes information about both the evolutionary history of organisms and the molecular processes underlying life. Species identification offers a tractable setting in which to investigate whether general-purpose language models can interpret one dimension of this information. An important direction for future research is to determine whether similar capabilities extend to other biological properties encoded in DNA, including gene structure, regulatory elements, and the functional consequences of genetic variation. The ability to connect biological knowledge with patterns directly observed in molecular sequences could ultimately enable language models to contribute to the discovery of biological regularities that have yet to be characterized.

## AI Disclosure Statement

We used OpenAI Codex to help develop experimental controls, implement and run evaluations, analyze predictions, prepare figures, search the literature, and draft and revise the manuscript. The language models evaluated in Section 4 supplied the species predictions. We used the recorded source organisms as ground truth.

## Impact Statement

DNA-1000 measures how language models interpret coding sequences. Each query has a known source among 50 candidates. In biodiversity surveys, a specimen may belong to a species absent from the reference set. A forced choice can then turn recognition of a related lineage into a false species record. Such applications require an option to abstain and independent validation of species assignments.

## A. Reference panel and record selection

We screened 4,176 distinct KEGG GENES records in stages across 59 candidate species and 48 gene families. We grouped genes by conserved cellular role, without assuming uniform expression or one-to-one orthology. We checked the reading frame, terminal stop codon, and agreement with the annotated protein sequence. The 1,000 coding sequences span 240 to 3,849 nucleotides and contain 1,146,108 nucleotides in total.

**Table A1.** The 50 reference organisms. Group labels summarize sampling at different taxonomic ranks.

| Sampling group | *n* | Reference organisms |
|---|---|---|
| Bacteria | 8 | *Aquifex aeolicus*, *Thermotoga maritima MSB8*, *Thermus thermophilus HB8*, *Synechocystis sp. PCC 6803*, *Corynebacterium glutamicum ATCC 13032*, *Bacillus subtilis subsp. subtilis 168*, *Caulobacter vibrioides CB15*, *Escherichia coli K-12 MG1655* |
| Archaea | 6 | *Methanocaldococcus jannaschii*, *Thermococcus kodakarensis*, *Haloferax volcanii DS2*, *Sulfolobus acidocaldarius DSM 639*, *Nitrosopumilus maritimus*, *Candidatus Lokiarchaeum ossiferum* |
| Amoebozoa | 1 | *Dictyostelium discoideum* |
| Diatoms | 1 | *Phaeodactylum tricornutum* |
| Red and green algae | 2 | *Cyanidioschyzon merolae*, *Chlamydomonas reinhardtii* |
| Land plants | 6 | *Physcomitrium patens*, *Selaginella moellendorffii*, *Amborella trichopoda*, *Oryza sativa japonica*, *Sorghum bicolor*, *Arabidopsis thaliana* |
| Fungi | 4 | *Schizosaccharomyces pombe*, *Saccharomyces cerevisiae*, *Coprinopsis cinerea*, *Agaricus bisporus var. bisporus H97* |
| Choanoflagellates | 1 | *Salpingoeca rosetta* |
| Sponges and cnidarians | 2 | *Amphimedon queenslandica*, *Nematostella vectensis* |
| Protostomes | 4 | *Magallana gigas*, *Caenorhabditis elegans*, *Apis mellifera*, *Drosophila melanogaster* |
| Invertebrate deuterostomes | 2 | *Strongylocentrotus purpuratus*, *Branchiostoma floridae* |
| Non-mammalian vertebrates | 7 | *Petromyzon marinus*, *Callorhinchus milii*, *Oryzias latipes*, *Latimeria chalumnae*, *Xenopus tropicalis*, *Anolis carolinensis*, *Gallus gallus* |
| Mammals | 6 | *Ornithorhynchus anatinus*, *Monodelphis domestica*, *Mus musculus*, *Rattus norvegicus*, *Pan troglodytes*, *Homo sapiens* |

**Table A2.**
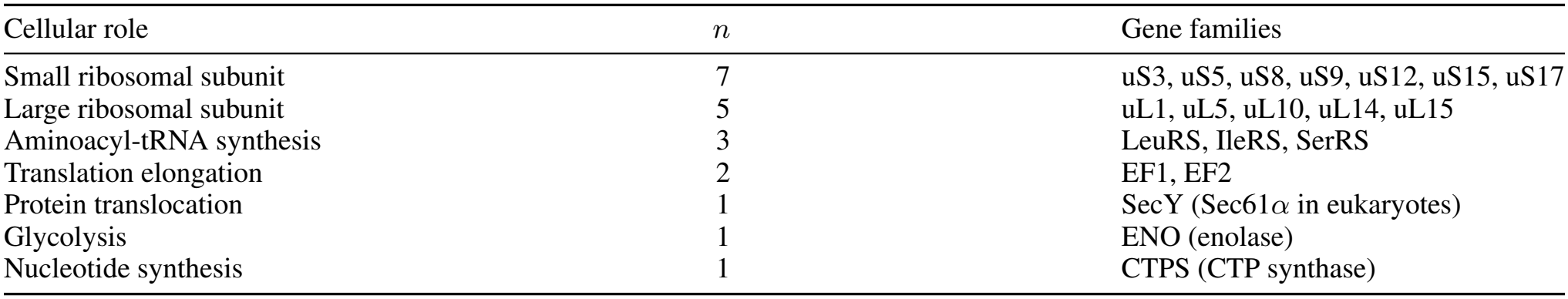
The 20 gene families. Each family contributes 50 coding sequences.

| Cellular role | *n* | Gene families |
|---|---|---|
| Small ribosomal subunit | 7 | uS3, uS5, uS8, uS9, uS12, uS15, uS17 |
| Large ribosomal subunit | 5 | uL1, uL5, uL10, uL14, uL15 |
| Aminoacyl-tRNA synthesis | 3 | LeuRS, IleRS, SerRS |
| Translation elongation | 2 | EF1, EF2 |
| Protein translocation | 1 | SecY (Sec61α in eukaryotes) |
| Glycolysis | 1 | ENO (enolase) |
| Nucleotide synthesis | 1 | CTPS (CTP synthase) |

### Representative selection

Within each family and domain, we took the longest eligible CDS per species and used the median of these lengths as a reference. We retained sequences 0.72 to 1.46 times that length, with one exception for a complete 402-nucleotide mouse *Rpl10a* isoform. For the 272 combinations with multiple eligible records, we prioritized cytosolic annotation, gene symbol match, explicit protein name, and proximity to the reference length, in that order. Gene identifiers resolved ties.

## B. Recognition across the 20 gene families

Each row of Figure 5 follows one species across 20 genes. Each column compares 50 species within a single family.

**Figure 5.**
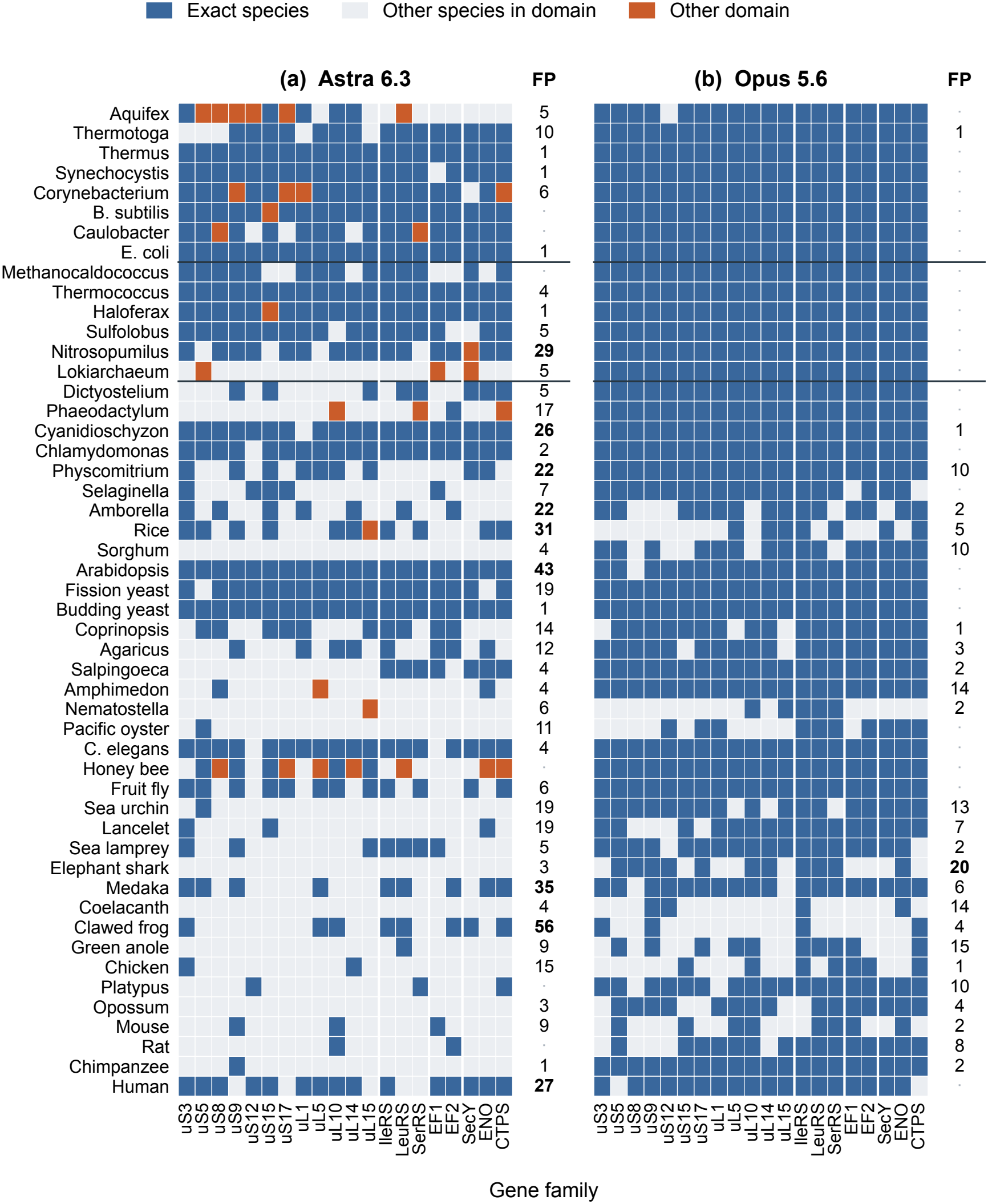
One query per fresh session. Black rules separate Bacteria, Archaea and Eukarya. The false positive count (FP) gives the number of times a model predicts that row’s species on the other 980 sequences. Dots denote zero and bold counts denote at least 20. Columns cover 12 ribosomal proteins, three enzymes that charge transfer RNAs, two elongation factors and three other proteins.

## C. Recognition of closely related species

In the single-sequence evaluation, each model sees each member of a pair in a separate session with all 50 candidates. Table C1 distinguishes the ability to select a member of the pair from the ability to identify both members from the same gene family.

**Table C1.** Recognition of closely related species in fresh sessions. Of the 40 queries per pair, *either* counts predictions of either member and *exact* counts correct species predictions. *Both* counts families with two correct predictions out of 20. *Outside* counts predictions of either name on the other 960 sequences.

|  | Astra 6.3 |  |  |  | Opus 5.6 |  |  |  |
| Source pair | Either | Exact | Both | Outside | Either | Exact | Both | Outside |
|---|---|---|---|---|---|---|---|---|
| Human and chimpanzee | 28 | 16 | 0 | 16 | 40 | 38 | 18 | 0 |
| Mouse and rat | 7 | 5 | 1 | 7 | 33 | 23 | 8 | 0 |
| Rice and sorghum | 23 | 10 | 0 | 22 | 37 | 22 | 6 | 0 |

In the earlier batched evaluation, GPT-6.2 Astra selects rice or sorghum for 55.0% of the grass sequences and just 3.6% of the others. Yet the distribution across the three response categories is identical for the two sources. Of the 20 sequences from *each* grass, it labels seven as rice, four as sorghum and nine as another species. Only 11 of the 22 grass predictions identify the right member, and only one family yields two correct assignments (Figure 6). The grass lineage is recognizable even when the model shows no overall preference for the correct member of the pair.

**Figure 6.**
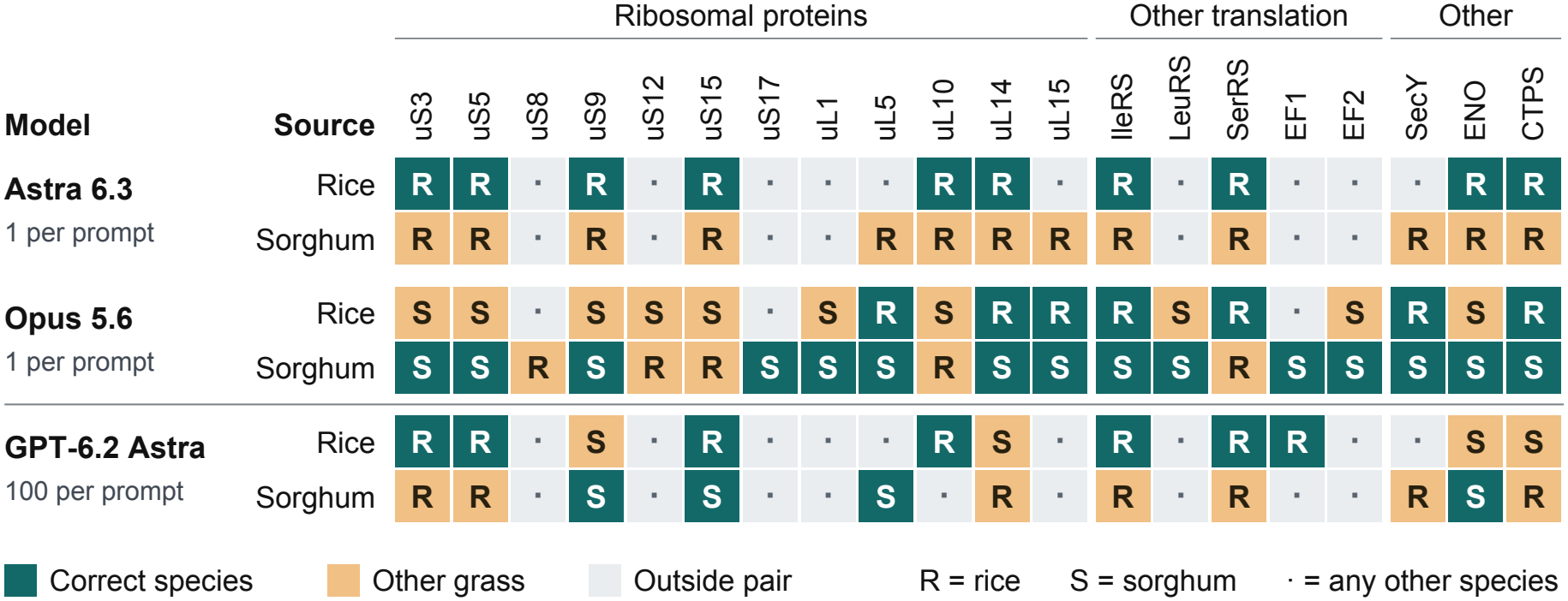
Species predictions for rice and sorghum by gene family. Each column contains one sequence from each grass per model. Two green cells indicate correct identification of both species. The bottom rows show the earlier batched evaluation.

## D. Relatedness, sequence similarity and errors

### Ranking alternatives

We translate each sequence with an initial methionine and omit the terminal stop. Within each family we align the 1,225 protein pairs globally using BLOSUM62 (Henikoff & Henikoff, 1992), with gap penalties of 10 to open and 0.5 to extend. Identity counts matches divided by all columns, including gaps. We use median identity over the other 19 families, assign midranks to ties and split credit proportionally at a cutoff. The ranks measure relative similarity within the panel.

### Controlling for preferred labels

We score rank *r* as 100(35 *−r*)*/*34. We permute wrong names within families and reject permutations that create a hit (Table D1). A second test permutes species names on both sides of each error consistently across all families, preserving repeated confusions. Both single-sequence runs exceed this baseline (one-sided *p* = 0.0034 for Astra and 0.0001 for Opus).

**Table D1.** Proximity of wrong species choices in the original study. We include only errors within eukaryotes and subtract the permutation mean before rounding. Intervals use the resampling procedure in Appendix E.

| Original study | Errors | Proximity | Permutation mean | Excess [95% interval] |
|---|---|---|---|---|
| GPT-6.3 Astra | 510 | 61.7 | 52.8 | 9.0 [2.0, 15.7] |
| GPT-6 Astra | 566 | 59.1 | 50.8 | 8.3 [0.9, 15.5] |
| GPT-6.2 Astra | 558 | 59.8 | 52.3 | 7.5 [0.0, 14.8] |
| DeepSeek V4.1 Flash 1214 | 548 | 53.8 | 52.2 | 1.6 [−2.5, 5.9] |
| GPT-5.6 Luna | 468 | 52.8 | 50.5 | 2.3 [−1.4, 6.0] |

### Similarity and difficulty

For each query we compare the other 49 sequences in its family using one minus edit distance divided by the longer length. A ten-point increase in the highest similarity accompanies a 15.1-point drop in accuracy for Astra and a 10.7-point drop for Opus. After adjustment for species and family, the slopes are +2.8 and *−*0.02 points, both with wide intervals (Figure 7). The raw association is sensitive to which species and families contribute to each similarity range.

**Figure 7.**
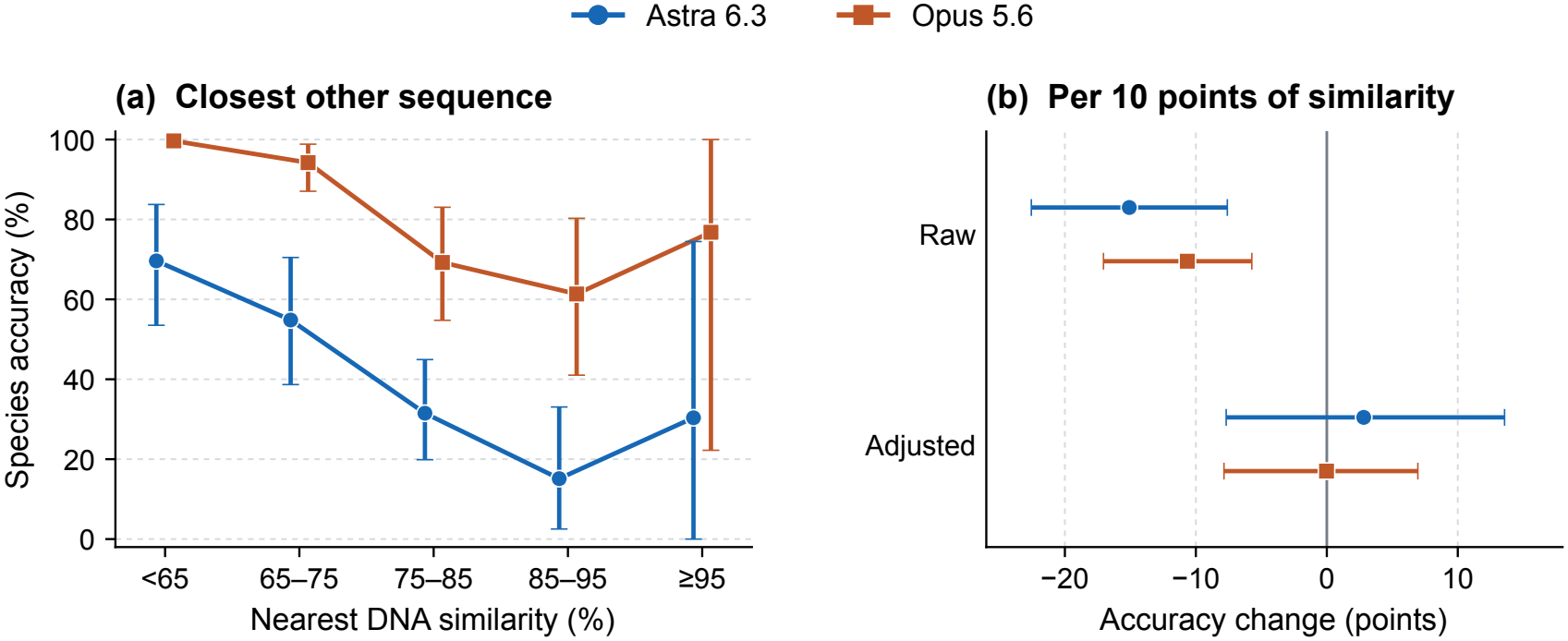
Similarity and accuracy in fresh sessions. (a) The bins contain 293, 259, 273, 119 and 56 queries. Only four species contribute to the highest bin. (b) Linear slopes give the change in accuracy for a ten-point increase in similarity before and after adding species and family fixed effects. Whiskers give 95% resampling intervals.

## E. Paired controls and uncertainty

### Shuffle controls

Both models see the same shuffled strings in different batch layouts. Relative to the natural batches, fresh sessions change species accuracy by +2.8 points [*−*3.6, 9.3] for Astra and *−*1.2 points [*−*5.0, 2.3] for Opus. Each shuffle includes both ends of the CDS. The prompt still describes a complete gene, although the shuffled string may no longer encode a functional protein.

### Errors after shuffling

For within-Eukarya errors shared by both conditions, codon shuffling increases mean rank from 11.5 to 19.3 for Astra and 6.5 to 11.5 for Opus. After adjustment for label frequency, proximity falls by 9.5 points [3.6, 15.7] and 5.9 points [*−*0.1, 12.0], respectively.

### Frequency profiles

We normalize counts separately for each sequence, then average the 19 training profiles of each species. We assign a query to the species with the smallest Euclidean distance to its profile. The amino acid classifier uses counts of the 20 amino acids and discards their order. The codon classifier counts all 64 in-frame triplets, including the terminal stop.

### Synonymous codons

Codon usage can vary substantially among species (LaBella et al., 2019). For each species, we pool codon counts across its 19 training genes. For an amino acid with *d >* 1 synonymous codons, we add 1*/d* to each count and normalize within that amino acid. We compare the resulting proportions with those in the query using squared differences. We weight each amino acid by its count in the query or give all observed amino acids equal weight. Omitting the initiator changes no predictions for the count-weighted rule. This rule achieves 96.8% accuracy on bacteria and archaea and 48.6% on eukaryotes. The 50 choices include many closely related eukaryotes and more widely separated bacteria and archaea.

### Uncertainty

Following Owen (2007), we resample species within domain and families independently with replacement. We pair draws and refit the regressions with species and family fixed effects. Predictions, ranks and permutation means stay fixed. The central 95% of 10,000 draws describes sensitivity to panel composition. These intervals exclude variation across model runs and random shuffles. Related species may remain correlated.

## F. Classifier errors and sensitivity to codon shuffling

### Errors among relatives

We apply the analysis in Section 4.4 to the classifier that uses all 64 codon frequencies. For its 385 errors within Eukarya, mean proximity is 70.3, compared with 61.2 after random reassignment. Codon frequencies alone can therefore produce errors concentrated among relatives.

### Accuracy loss by classifier outcome

We stratify the matched batches from Section 4.5 by whether the 64-codon classifier identifies the source on natural DNA. We then measure each model’s loss in accuracy after codon shuffling within each group. Other aspects of composition may remain informative on classifier errors.

### Adjustment for species and gene family

Of the 407 classifier errors, 391 come from eukaryotes. To account for differences in which species and genes appear in each group, we regress the change in correctness for each query on an indicator of classifier error, with species and gene family fixed effects. The estimated gap in accuracy loss falls from 7.0 to 1.1 percentage points for Astra and from 30.1 to 16.4 points for Opus (Figures 8 and 9).

**Figure 8.**
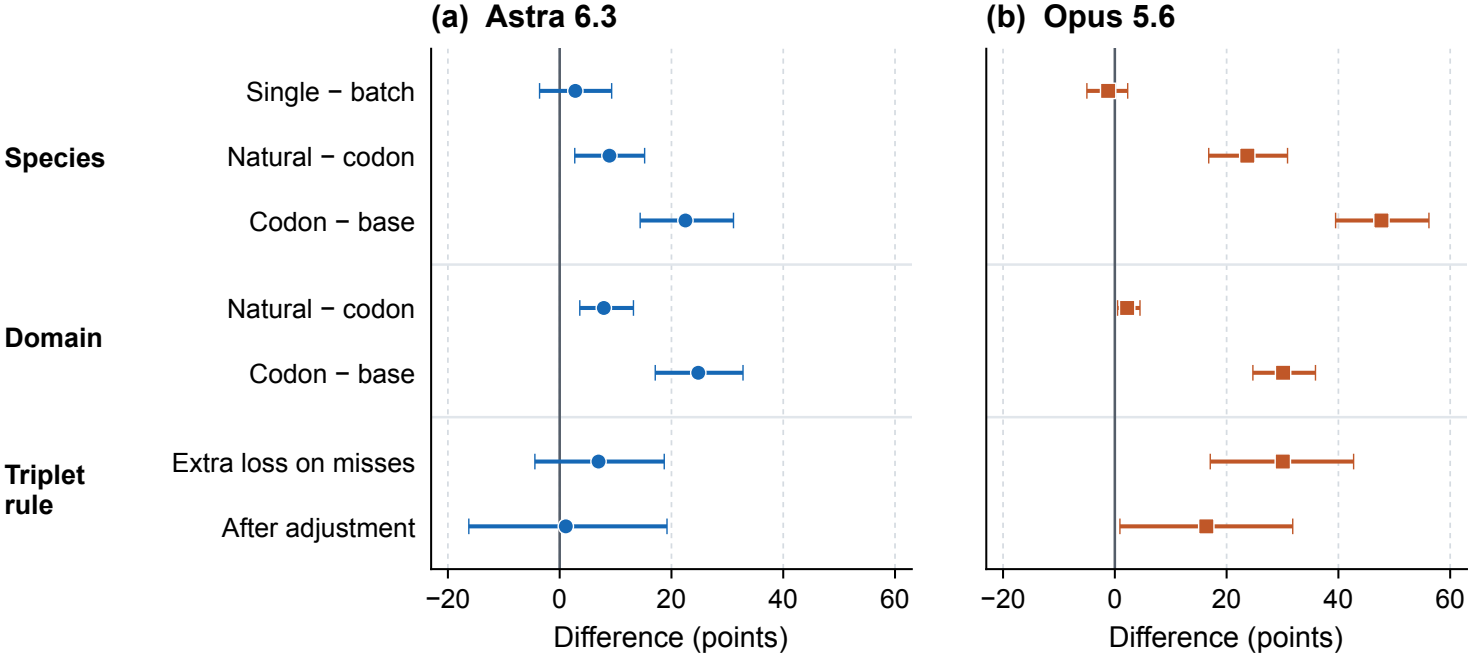
Paired differences on 1,000 queries over 10,000 resamples. Row one compares one query with 100 per prompt on natural DNA. The other rows use matched batches. The final two rows give the extra loss on sequences the 64-codon classifier misses, before and after adjusting for species and family (Appendix F).

**Figure 9.**
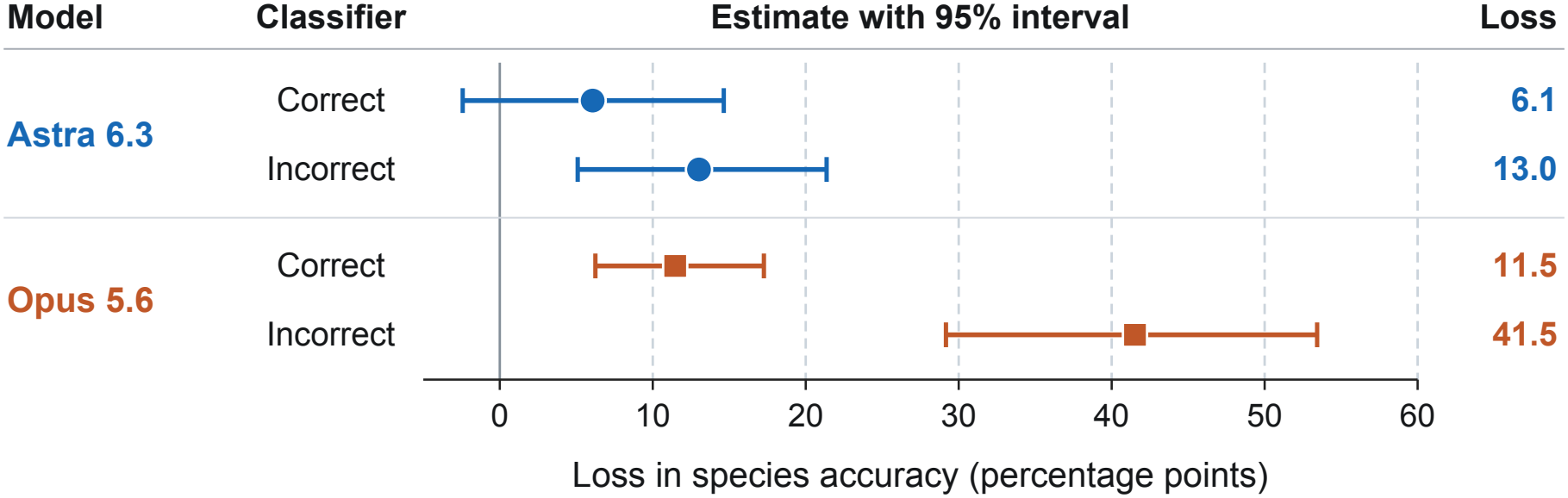
Both models lose more accuracy on sequences the codon classifier misses. The classifier predicts the correct species for 593 sequences and makes 407 errors. Points give each language model’s accuracy on natural DNA minus its accuracy on codon-shuffled DNA. Whiskers show 95% resampling intervals (Appendix E).

**Figure 10.**
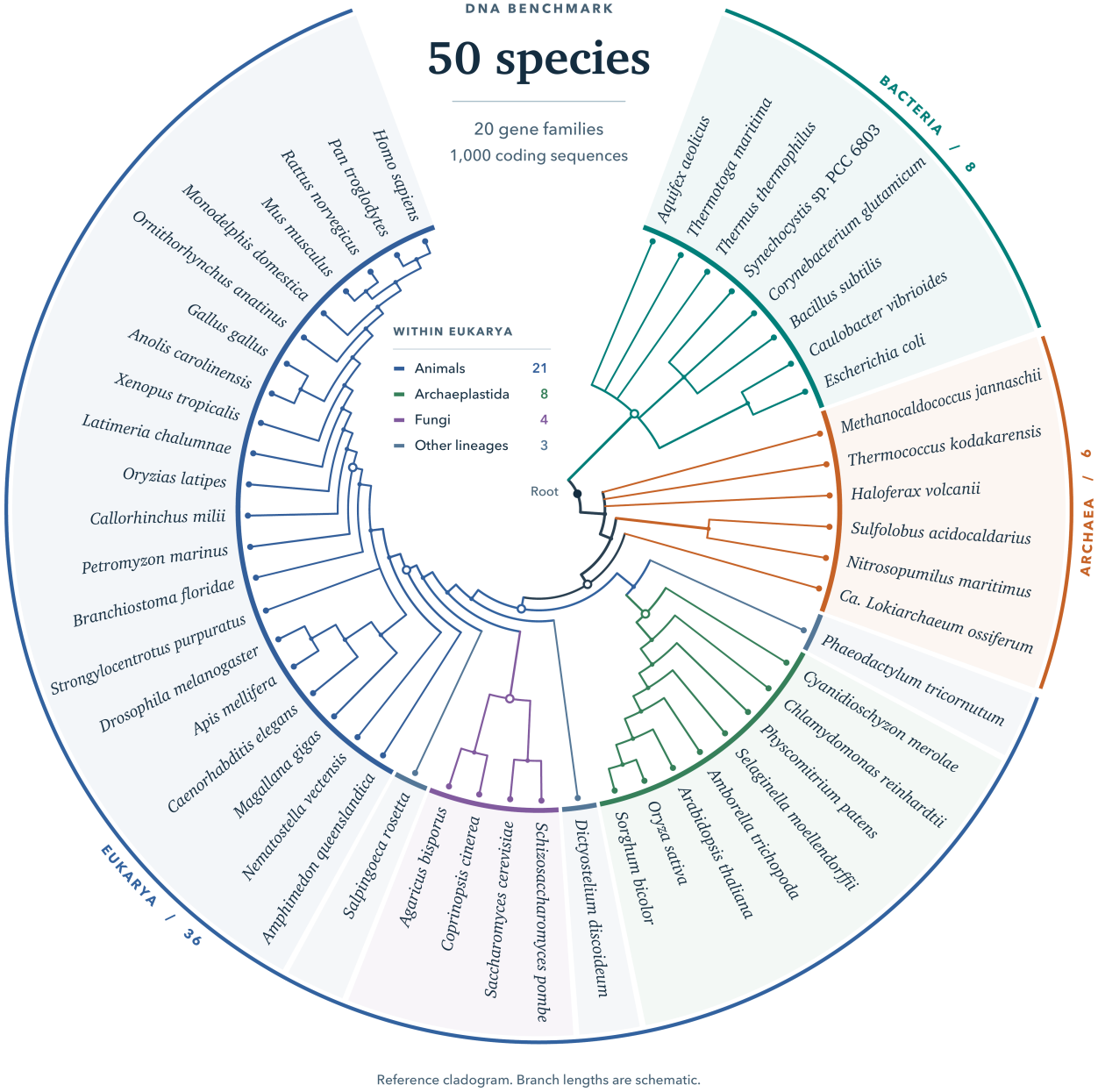
The same 20 gene families across 50 species. Each tip contributes one complete CDS per family. The outer arcs indicate the three categories used for domain scoring. Branch lengths are schematic. Table A1 lists the reference organisms.

### Choice of classifier

Grouping queries by the synonymous codon classifier instead reduces the adjusted gap for Opus from 16.4 [0.9, 31.8] to 7.1 [*−*8.2, 22.3] points. For Astra, the corresponding estimates are 1.1 [*−*16.3, 19.2] and *−*2.5 [*−*18.7, 13.8] points. The size of the gap therefore depends on how we measure codon preferences.

## G. Species sampling and evaluation contrasts

**Table G1.** Three comparisons from the same predictions. Each query retains all 50 choices, including when we analyze a particular pair of relatives.

| Comparison | Measurement |
|---|---|
| 50 species within a family | Species accuracy across the same 50 candidates for each family. |
| 20 families within a species | Number of genes yielding the correct domain or species and number of times other organisms receive that species label. |
| Close relatives within a family | Frequency of choosing either relative and number of families in which the model correctly identifies both. |

**Table G2.** Sequence information available under each control. Both shuffles start from the same natural CDS. The resulting strings need not encode functional proteins.

| Input | Preserved by construction | Interpretation |
|---|---|---|
| Natural CDS | Complete coding sequence | Measures recognition on the intact gene. |
| Shuffled codons | Length, base counts and all 64 in-frame codon counts | Comparison with natural DNA tests sensitivity to order at fixed codon usage. |
| Shuffled bases | Length and base counts | Comparison with shuffled codons tests the benefit of keeping triplets intact. |

